# Genomic signatures of cognitive evolution in birds

**DOI:** 10.64898/2026.11.26.769588

**Authors:** Aleksandra Denisova, Erich D. Jarvis, Jean-Nicolas Audet

## Abstract

The ability to invent novel behavioral solutions was a crucial factor in the success of *Homo* species. Beyond humans, high levels of innovation have evolved independently across several animal lineages, including birds. Birds provide a particularly striking example, with highly innovative species distributed across multiple clades, creating an opportunity to investigate whether independent origins of this phenotype involve recurring evolutionary mechanisms. To investigate the genomic basis of avian innovativeness, we analyzed high-quality long-read genomes from a broad sampling of avian species, leveraging recent genomic resources from the Vertebrate Genomes Project. To investigate both lineage-specific molecular changes and broader genomic correlates of innovativeness, we analyzed coding sequences in selected clades where highly innovative species occur among less innovative relatives, and examined the evolutionary rates of conserved non-exonic elements (CNEEs) across the avian phylogeny using innovation as a continuous trait. We identified candidate genes under recurrent positive selection, including those implicated in neural development and function, as well as maternal nutrient provisioning to developing embryos. In parallel, CNEEs overlapping differentially accessible regions in glial cells and specific glutamatergic neuronal population of the avian pallium showed stronger evolutionary constraint in more innovative lineages. Together, these findings link the evolution of avian innovativeness across distinct branches of the avian phylogeny to molecular changes spanning neural function, early developmental processes, and the regulation of gene activity in specific pallial cell populations.

## Introduction

The emergence of high levels of cognitive ability has occurred several times during evolution, with advanced cognitive abilities documented in primates ^1^, birds ^2–7^, and cephalopods ^8^. These distantly related groups offer opportunities to investigate the evolutionary mechanisms underlying complex cognition and explore whether similar cognitive abilities arise through shared or lineage-specific neural and molecular substrates. Indeed, comparative studies of primates and birds have identified several shared features associated with complex cognition, including large numbers of neurons in the association pallium, regions analogous to the prefrontal cortex, extensive dopaminergic innervation of association areas, and neurophysiological mechanisms capable of supporting working memory^3,9^.

Recent comparative studies of the avian and mammalian pallium also suggest that similar cognitive functions can be supported by different developmental and molecular mechanisms ^10–12^. This divergence is particularly pronounced among glutamatergic excitatory neurons, which differ between birds and mammals in their developmental origins, gene expression profiles, and regulatory programs. Even pallial sensory circuits with comparable connectivity are assembled from glutamatergic neurons originating from different progenitor domains and developmental stages in chick and mouse. In contrast, GABAergic neurons and non-neuronal cell populations show greater evolutionary conservation ^11^. However, comparisons between distantly related clades cannot necessarily reveal the evolutionary changes underlying variation in cognitive abilities among more closely related species. The neural and molecular differences accumulated over deep evolutionary timescales may differ from those associated with more recent phenotypic diversification within clades. Whether variation in neuronal populations and their regulatory programs underlies differences in cognitive abilities at this shallower evolutionary scale remains largely unknown. In particular, it is unclear whether repeated increases in behavioral innovation across avian lineages are associated with recurrent changes in glutamatergic neurons or involve other cell types and molecular mechanisms.

Answering this question across a phylogeny requires a cognitive phenotype that can be scored in hundreds of species. Behavioral innovation, defined as the ability to generate novel solutions to new or previously encountered problems ^1^, fulfills this requirement. Unlike laboratory assays, innovation rate is derived from field observations and is available, corrected for research effort, for thousands of bird species ^13,14^. Innovations can be partitioned into food-type innovations, which reflect dietary flexibility, and technical innovations, which involve new foraging techniques or manipulative behaviors and are the component most closely tied to problem solving ^15^. Innovation rate shows consistent associations with neuroanatomical and ecological variables. More innovative species are more likely to colonize novel habitats and to persist in human-modified environments^14^. Innovation rate also correlates with relative brain size ^15^ and size of the mesopallium ^15,16^. However, comparative brain-size analyses are sensitive to the source of measurements and to model specification and can support contradictory conclusions about the drivers of cognitive evolution ^17^. Whether innovation has evolved largely in association with changes in brain size or has emerged independently in different avian lineages remains unknown.

The most probable cognitive ability leading to the production of technical innovations is problem-solving ^18^. Across 23 songbird species, problem-solving performance also covaries with the complexity of vocal learning and with relative brain size^19^. The nidopallium caudolaterale (NCL) and mesopallium^15^ are among the main candidate brain regions implicated in problem-solving and, potentially, technical innovativeness. The NCL is considered a functional analogue of the mammalian prefrontal cortex ^3^, while both regions are involved in higher-order associative processing and contain glutamatergic excitatory projection neurons^16^.

Direct evidence that variation in innovativeness is accompanied by variation in glutamatergic signaling comes from a pair of closely related Barbados finches: the highly innovative *Loxigilla barbadensis* showed higher expression of the NMDA receptor subunits that promote synaptic plasticity (*GRIN1, GRIN2B*), whereas its conservative relative *Melanospiza bicolor* expressed more of the glutamatergic genes that restrain synaptic plasticity (*GRIN2A, GRM2, GRM3* and *GRM4*), especially in pallial areas that correspond to mammalian cortical areas ^20^. Glial cells have received far less attention in comparative cognition, although oligodendrocyte myelination is required for motor learning in mice^21^ and astrocytic activity can induce synaptic potentiation and enhance memory^22^, and glia are among the most conserved cell classes of the vertebrate telencephalon^12,23^. Together, these findings highlight glutamatergic neurons and glial cells as potential contributors to variation in behavioral innovation. Although these cell populations show different degrees of evolutionary conservation across amniotes, it remains unknown whether variation in innovation among birds involves recurrent changes in the same cell types and molecular pathways.

Since innovativeness was first defined and described ^1^, research in this field has primarily focused on comparative anatomy and ecology. In parallel, the search for genetic mechanisms underlying cognitive traits, such as spatial learning^24^ or vocal learning^25^, has been successfully pursued in several independent studies. In vocal-learning birds, genome-wide scans have identified convergently accelerated non-coding regions^26^, and in vocal-learning mammals, analyses have identified proteins under convergent constraint and convergent losses of motor-cortex enhancers^27^. However, evidence for convergent molecular evolution associated with vocal learning remains mixed, with some studies finding limited support for convergence at the protein sequence level ^28^. A similar pattern is seen in the repeated evolution of cavity nesting in songbirds, where convergent brain gene expression is limited to a narrow set of genes ^29^. A comparative genomic study^30^, focusing on tool use in crows, found that despite the striking behavioral convergence between the New Caledonian crow and the Hawaiian crow, signatures of positive selection in protein-coding genes were limited and inconsistent. Instead, the identified signals were weak, scattered across genes involved in development and morphology, and often associated with traits such as bill shape that may facilitate tool manipulation rather than cognition. Taken together, these findings highlight the complexity of the genetic basis of cognitive traits. Although behavioral innovation can be quantified across a broad range of species, its expression reflects the interplay of multiple factors, including cognitive abilities, ecological conditions, and opportunities for behavioral observation. Nevertheless, its repeated evolution across avian lineages provides an opportunity to investigate the genetic and molecular changes associated with the emergence of innovative behavior, although these changes may not necessarily be shared across independent evolutionary trajectories or have large individual effects.

In this study, we use comparative genomic approaches to investigate the genomic basis of behavioral innovation in birds. We take advantage of high-quality genome assemblies generated within the framework of the Vertebrate Genomes Project (VGP), which provide a consistent genomic resource across a broad range of avian lineages^31^. We first ask how technical innovation is distributed across the avian phylogeny and whether its phylogenetic signal differs from that of brain size, body mass and life-history traits. This establishes whether innovation can be treated as a trait with its own evolutionary history, and whether its distribution is consistent with repeated, independent origins.

Protein-coding and CNEEs offer complementary perspectives on molecular evolution: changes in coding sequences can directly alter protein function, whereas CNEEs may contribute to phenotypic evolution through changes in gene regulation. Using coding-sequence alignments generated by TOGA (Tool to infer Orthologs from Genome Alignments)^32^, we test for episodic positive selection in clades where highly innovative species occur among less innovative relatives. For CNEEs, we use RERConverge^33^ to test whether relative evolutionary rates are associated with continuous variation in innovativeness across species. We further examine the overlap between CNEEs and differentially accessible chromatin regions in specific pallial cell populations. Together, these analyses allow us to investigate both recurrent molecular signatures associated with independent evolutionary increases in innovativeness and broader genomic correlates of variation in this complex behavioral phenotype across birds.

## Methods

### Phylogenetic relationships

For analyses of phylogenetic signals, we used a phylogenetic tree generated with the R package clootl ^34^ which provided the broadest taxonomic coverage and allowed us to include all bird species with reliable innovation-rate estimates. For subsequent evolutionary analyses, we used the VGP phylogeny (https://github.com/VGP/vgp-trees/blob/main/phase-1/roadies_v1.1.16b.nwk), inferred from genome assemblies generated as part of the VGP Phase I project using the ROADIES framework^35^. This preliminary species tree was constructed from 579 species and provides a genome-based phylogenetic framework for comparative evolutionary analyses.

### Innovation rate data

Data on the research effort-corrected innovation rate are available in previously published databases ^13,14^. Residuals from a linear regression model were used as the level of innovativeness, where the logarithm of the number of innovations is the dependent variable, and the logarithm of research effort is the independent variable.

### Phylogenetic signal of innovation traits

To determine whether innovation propensity is evolutionarily conserved, we quantified phylogenetic signals for all innovation phenotypes and predictor variables using both Blomberg’s K and Pagel’s λ. All calculations were performed in R version 4.4.3^36^ using the phylosig function from the phytools package^37^. To account for potential biases arising from differences in research effort among species, we applied a minimum research effort threshold of 50, excluding species with fewer than 50 recorded innovation-related observations. This threshold was chosen to reduce the influence of poorly sampled species while retaining broad taxonomic coverage. To assess the robustness of the results to more stringent filtering, we repeated the analyses using thresholds of 100 and 500, progressively restricting the dataset to species with higher levels of research effort.

### Visualization of the avian phylogeny

For each avian order, one representative family was illustrated with a silhouette from PhyloPic (https://www.phylopic.org), used under CC0 1.0, Public Domain Mark 1.0, CC BY 3.0/4.0 or CC BY-SA 3.0 licenses. The time axis (million years ago, Ma) and the dashed arcs marking the Cretaceous–Paleogene (66.0 Ma) and Paleogene–Neogene (23.0 Ma) boundaries follow the presentation of divergence times^38^.

### Species selection for coding sequences (CDSs) selection analysis

TOGA alignments generated by Kirilenko et al.^32^ were used for the CDS analysis (data available at https://genome.senckenberg.de/download/TOGA/). Of the 483 unique species represented in the alignments, 242 had available data on technical, food-type, or total innovation rates. Species pairs were selected to maximize the contrast in innovation rates while minimizing phylogenetic distance. Preference was given to pairs of closely related species, ideally belonging to the same genus, with highly innovative species having an innovation rate above 1 and less innovative species having a rate below 0. Where no such pairs were available, a threshold of 0.3 was used to identify species with relatively low innovation rates. When suitable pairs within the same genus could not be identified, species from the same family or order were considered. Paired species were also required to have broadly comparable geographic ranges and a research-effort score greater than 10. Relative brain sizes were considered during pair selection, with preference given to pairs in which the less innovative species had a larger relative brain size, thereby reducing the likelihood that differences in innovation rates could be attributed solely to differences in relative brain size. Based on these criteria, 26 species forming 11 clusters of closely related species were selected for the CDS analysis.

### Positive selection analysis

Coding sequence alignments generated using TOGA^32^, a computational pipeline that integrates orthology inference with gene annotation by identifying orthologous genomic regions across species, were used in the analysis. We used the PRANK ^39^ program to re-align the selected sequences, as it was shown to be the least susceptible to alignment errors leading to false findings in subsequent evolutionary analysis ^40^. To search for coding sequences that are under positive selection in several branches, where we assume an independent convergent occurrence of a high level of innovation, we used a combination of busted-e ^41^, aBSREL ^42^, and MEME ^43^methods. With the help of busted-e, we carried out initial testing for the presence of positive selection in at least one of the tested branches. The advantage of busted-e models is the presence of an additional class of positions with very high dN/dS, where incorrectly aligned columns presumably fall, which reduces the number of false positives. Next, using aBSREL, we looked at which branches the selection took place among the filtered CDS alignments. Then, MEME was used to search for specific positions that may be under selection. The analysis covered 15,984 TOGA coding-sequence alignments. Positive selection was tested with aBSREL on the 13 high-innovation branches, and a gene was considered recurrently selected if positive selection was detected on at least two of these branches.

### CNEE alignments extraction and branch length re-estimation

A total of 272,811 CNEEs identified by Sackton et al.^44^ were used in the analysis. CNEE coordinates were first converted from the GRCg6a reference assembly to bTaeGut7, and the corresponding genomic regions were then extracted from the multispecies whole-genome Cactus alignment. A reference-based whole-genome multiple sequence alignment generated as part of the VGP was used, comprising 137 avian species in MAF format (vgpBirds.137way.GCA_048771995.1), with innovation rate data available for 92 species. For each CNEE, branch lengths were independently re-estimated using phyloFit from the PHAST package. Parameter estimation was performed under the REV nucleotide substitution model using the expectation-maximization algorithm at high numerical precision. The resulting element-specific trees with re-estimated branch lengths were then used in downstream analyses with RERConverge.

### Relative Evolutionary Rate Analysis

Relative evolutionary rates (RERs) were computed using the RERconverge package^33^. Four transformations of the path-length matrix were compared: none, log, asinh, and square root.

Transformations were compared using the median-based inflation statistic (λ) of the parametric p-values of the 5,000 CNEEs with the lowest p; values were similar across transformations (log 19.6, none 20.4, asinh 21.5, square root 21.9; Supplementary Data 4), and the log transformation, which gave the lowest value, was used for all downstream analyses. Because this statistic is calculated on the top-ranked CNEEs only, it is not a genome-wide measure of inflation. Subsequently, 81 CNEEs annotated as exonic (liftOver artifacts) were removed. A further 61 CNEEs with insufficient data across species were excluded, leaving 272,669 CNEEs for analysis. For each CNEE, the Pearson correlation between species-level RER values and the phenotype was computed. Empirical p-values were derived from 2,000 random permutations of the phenotype vector, where the p-value was defined as the proportion of permutations with |ρ| ≥ the observed |ρ|. The false discovery rate (FDR) was controlled using three approaches: Benjamini–Hochberg correction on parametric p-values, Benjamini–Hochberg correction on permutational p-value, and a global empirical FDR estimated directly from the permutation distribution. CNEEs with nominal association (hereafter, nominally associated CNEEs) were defined as those meeting these conditions: (i) permutational p-value < 0.05 (nominal significance) and (ii) sign stability ≥ 80%, assessed by leave-one-out jackknife over all 92 species (Supplementary Data 4).

### Gene Attribution

CNEEs were attributed to genes using genomic proximity with category-specific distance criteria. Only CNEEs located within genes (introns, 5′ UTR, 3′ UTR) or in close regulatory regions (promoter ≤ 3 kb from transcription start site (TSS); downstream ≤ 300 bp from gene end) were attributed. Distal intergenic CNEEs (> 3 kb from any TSS) were excluded from gene-level analyses to avoid confounding between CNEE count and gene-level statistics.

### Identification of Differentially Accessible Regions (DARs)

Cell-type-specific DARs were identified using the published chicken telencephalon single-cell ATAC-seq atlas (GEO: GSE262321), comprising 23,689 cells from two biological replicates ^12^. Reads were aggregated into pseudobulk profiles for each cell type × sample combination to account for biological replication and reduce single-cell pseudoreplication. Differential accessibility was assessed using DESeq2 (v1.42+) with the design formula ∼ sample + cell_type, with sample included as a blocking factor. Library size normalization was performed using the poscounts method, and sum-to-zero contrasts were used to assess the accessibility of each cell type relative to the mean across cell types. DARs were defined as peaks with log2 fold change >1 and Benjamini–Hochberg-adjusted p < 0.05. Multiple-testing correction was performed independently for each cell-type contrast. In total, 801,499 DARs were identified across 30 cell types, following the analytical strategy described previously ^12^. To test CNEE–DAR enrichment, a CNEE was considered to overlap a DAR if more than 50% of its length lay within the DAR. For each cell type and each direction of correlation (sign of ρ), the −log10 permutation p-values of overlapping and non-overlapping CNEEs were compared with a one-sided Wilcoxon rank-sum test (effect size: rank-biserial correlation), and p-values were adjusted by the Benjamini–Hochberg procedure across all 46 tests (23 annotated cell types × 2 directions).

## Results

### Technical innovation evolved repeatedly across the avian phylogeny

In the natural environment, innovativeness may facilitate the exploitation of novel resources and opportunities and thereby contribute to adaptation to changing ecological conditions. If technical innovation is partly shaped by shared evolutionary history, closely related species might be expected to show similar levels of innovative behavior. However, when we examine the distribution of technical innovation across the avian phylogenetic tree, we find that closely related species can exhibit remarkably different rates of innovation in different parts of the tree (Fig. 1A). This pattern raises the question of whether innovation is phylogenetically constrained to a similar extent as other ecological, morphological, and life-history traits.

**Figure 1.**
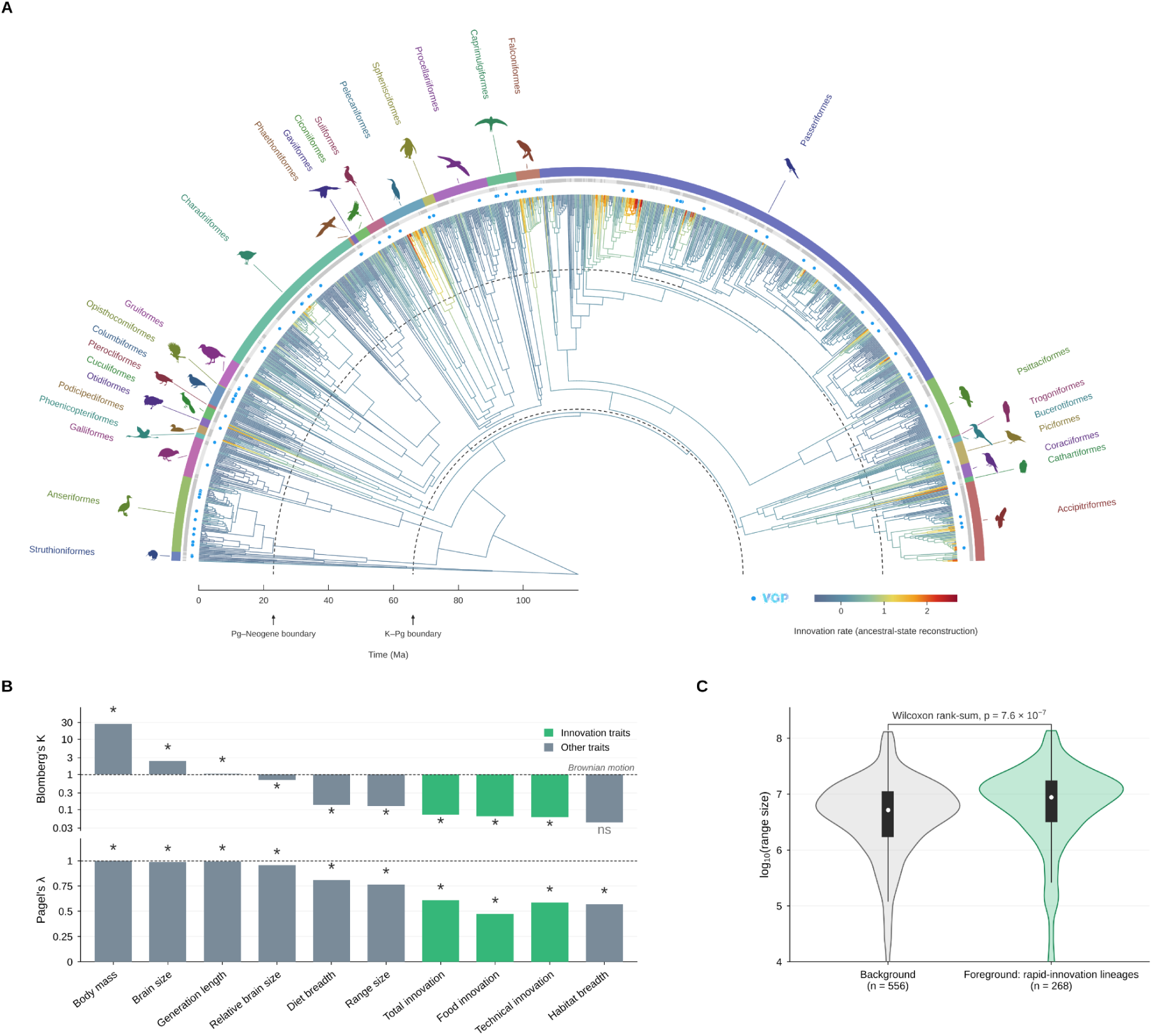
Evolution of innovative behavior and other life-history traits in birds. (A) Avian phylogeny with mapped innovation level. Each order is labeled and represented by a silhouette of one family; species with genomes sequenced by VGP are marked with blue dots. The time axis is in million years (Ma), and dashed arcs mark the K–Pg and Pg–Neogene boundaries. High innovation arose independently in several distant clades. (B) Phylogenetic signals (Blomberg’s K, top; Pagel’s λ, bottom) for morphological, life-history, and behavioral traits; innovation traits are shown in green. K is plotted on a logarithmic axis, and dashed lines indicate K = 1 and λ = 1, the expectation under Brownian motion. Asterisks indicate statistically significant values (p < 0.05 after Benjamini–Hochberg correction); ns, not significant. Innovation (total/technical/food) and range size show low K but significant λ, unlike brain- and body-size traits, which show strong signal for both metrics. (C) Range size of species in clades with (foreground, green) and without (background, gray) an inferred origin of innovative behavior (Wilcoxon rank-sum test, p = 7.6 × 10⁻⁷).

To assess the extent of phylogenetic dependence in innovation, we followed Kamilar and Cooper^45^. We compared technical, food-type, and total innovation with a set of ecological, morphological, and life-history traits using two standard measures of phylogenetic signal, Blomberg’s K^46^ and Pagel’s λ^47,48^ (Fig. 1B; Supplementary Data 1). According to measures of phylogenetic signal, body mass showed the strongest phylogenetic signal (n = 830, K = 27.41, p = 0.001; λ = 1.00, p < 0.001), followed by generation length (n = 772, K = 1.04, p = 0.001; λ = 0.99, p < 0.001) and relative brain size (n = 662, K = 0.69, p = 0.001; λ = 0.96, p = 1.96 × 10^-207^). Among the ecological and behavioral traits, diet breadth (n = 830, K = 0.14, p = 0.001; λ = 0.81, p = 7.21 × 10^-66^) and range size (n = 824, K = 0.12, p = 0.003; λ = 0.76, p = 4.58 × 10^-90^) showed relatively higher K values, whereas total innovation (n = 830, K = 0.07, p = 0.004; λ = 0.61, p = 9.57 × 10^-41^), technical innovation (n = 830, K = 0.06, p = 0.015; λ = 0.59, p = 2.42 × 10^-43^), and food-type innovation (n = 830, K = 0.06, p = 0.008; λ = 0.47, p = 7.83 × 10^-25^) showed weaker but significant phylogenetic signals. Habitat breadth showed no significant K signal (n = 830, K = 0.04, p = 0.634), although λ indicated moderate phylogenetic dependence (λ = 0.57, p = 2.42 × 10^-37^). We also observed that clades characterized by rapid, independent origins of innovative behavior tend to occupy significantly larger geographic ranges than background lineages (Fig. 1C). This pattern suggests that enhanced behavioral flexibility facilitates the colonization of diverse environments across varying evolutionary timescales. The results presented here are based on analyses of 830 species using a conservative research effort threshold of 50. The same overall patterns were observed when the analyses were repeated using higher thresholds of 100 and 500 (509 and 76 species, respectively; Supplementary Data 1).

### Recurrent signatures of positive selection in protein-coding genes of independently derived innovative lineages

Technical innovation showed a relatively weak phylogenetic signal, suggesting that its variation across species is not solely constrained by shared evolutionary history. This pattern is consistent with repeated, potentially convergent evolution of technical innovation across the avian phylogeny. The recurrence of elevated innovation across distantly related lineages suggests that some genomic regions may represent genomic hotspots repeatedly recruited during the emergence of innovative phenotypes. To investigate whether these independent emergence of high innovation levels were accompanied by recurrent molecular changes, we examined protein-coding sequences using TOGA whole-genome alignments (Figure 2). We identified a set of coding genes showing repeated evolutionary changes across the branches associated with high innovation. Of the 15,984 alignments tested, 39 genes showed positive selection on at least one of the 13 high-innovation branches, 31 of them on two or more (Supplementary Data 2). Several genes exhibited similar patterns across phylogenetically independent lineages, suggesting that independent increases in innovation may have been accompanied by recurrent evolution at particular protein-coding genes.

**Figure 2.**
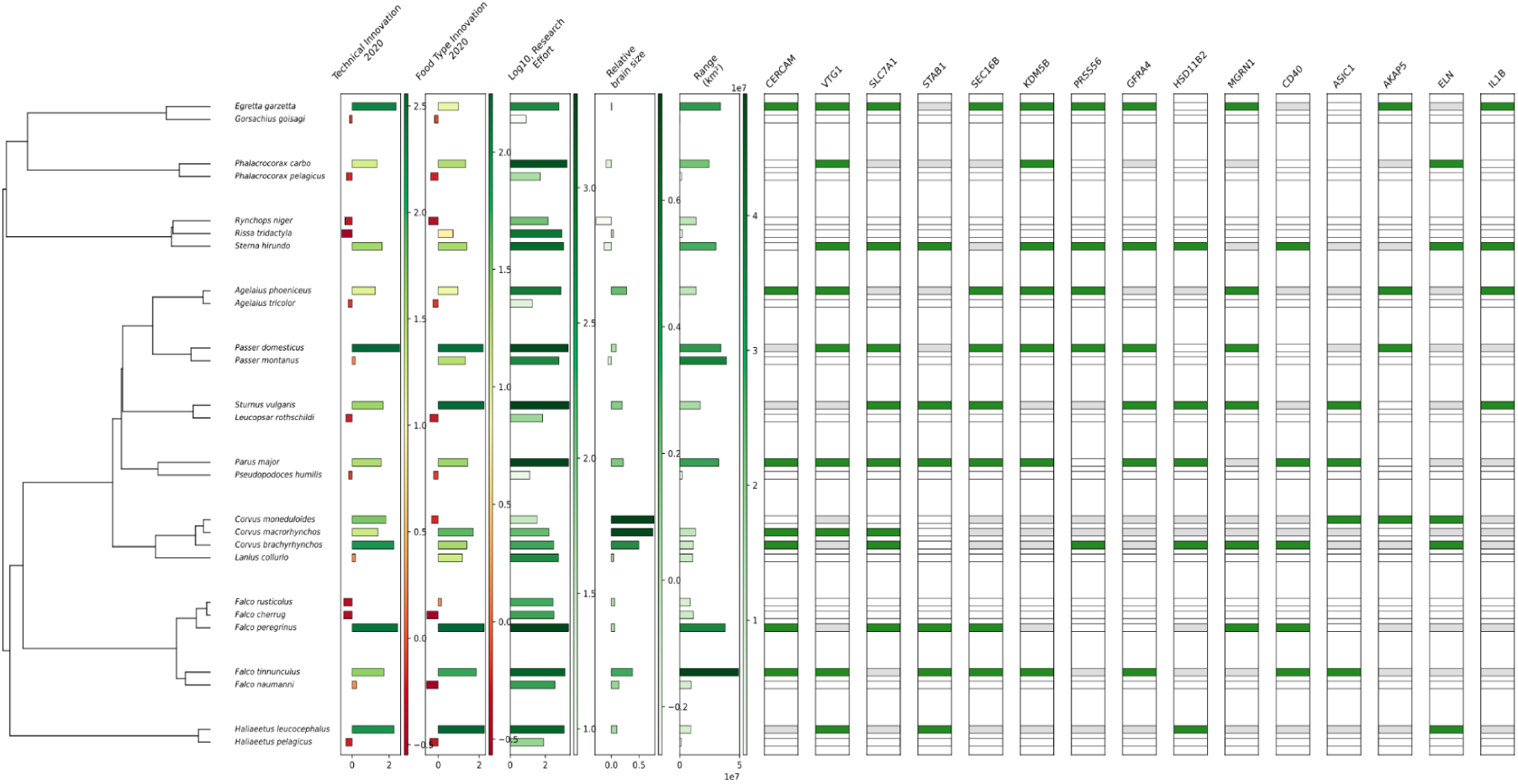
Candidate genes showing evidence of positive selection across independently evolving lineages of highly innovative birds. The phylogenetic tree shows the relationships among the bird species included in the analysis. The adjacent panels summarize species-level characteristics, including technical and food-type innovation rates, research effort, relative brain size, and geographic range. The gene panels show the 15 genes with the greatest overlap in positive selection signals across highly innovative lineages, among all genes showing evidence of positive selection in multiple lineages. Green rectangles indicate branches in which positive selection was detected for the corresponding gene; gray rectangles indicate tested branches without significant evidence of positive selection, while white rectangles indicate branches that were not tested, either because the corresponding sequence was unavailable or because the lineage was not classified as highly innovative.

We used MEME to identify the specific sites of these changes but found no recurrent mutations occurring at homologous positions across independent evolutionary events. Identified genes span diverse biological functions, including neuronal signaling and development, cellular communication, metabolism and regulation of tissue function, and their recurrent changes were distributed across multiple independent branches of the avian phylogeny rather than being confined to a single lineage. Among these loci, *VTG1* is particularly notable because its protein sequence has previously been linked to avian life-history evolution^49^. The amino acid composition of *VTG1* was reported to co-vary with embryo incubation time across birds, with a higher proportion of essential amino acids associated with longer incubation periods. In our data, *VTG1* exhibited recurrent sequence changes across independent lineages with high innovation (Figure 2).

### Innovation rate is associated with reduced evolutionary rates in differentially accessible regions of specific glial and excitatory cell types

We next examined whether the evolutionary rates of CNEEs were associated with technical innovation (Figure 3A) and characterized the genomic and cell-type-specific regulatory context of the most strongly associated elements. Of the 272,669 CNEEs analyzed, 7,350 met the criteria for nominally associated CNEEs (see Methods) and were retained for downstream analyses. None of these CNEEs remained significant after genome-wide multiple-testing correction (lowest FDR = 0.0833), so they should be regarded as nominally associated candidates rather than confirmed associations. Importantly, these criteria required both nominal significance based on phenotype permutations and stable correlation direction across leave-one-out analyses of all 92 species, reducing the likelihood that the observed associations were driven by individual species. Among these nominally associated CNEEs, 3,804 showed positive correlations, consistent with accelerated evolution, while 3,546 showed negative correlations, consistent with evolutionary conservation. The genomic annotations and associations of the top-ranked CNEEs are summarized in Supplementary Data 4. Most of the strongest associations were observed for CNEEs located in distal intergenic regions, with both positive and negative correlations with innovation scores. Several highly ranked elements overlapped promoter or intronic regions of genes with diverse regulatory and neuronal functions. Among these, mCE953392 had the lowest nominal p-value and was located approximately 2.7 kb upstream of the homeobox transcription factor *NOTO* (ρ = −0.359, *p =* 6.86 × 10⁻⁷, FDR = 0.0833). Other highly ranked elements were located within or near *TCF7L2*, a transcriptional regulator involved in Wnt signaling, *CELF2*, an RNA-binding protein, and the transcription factors *TFAP2B* and *TFAP2D*. Additional associated elements were located near genes including *NRP2*, *REV1*, *N6AMT1*, *KIAA1328*, *BRMS1L*, *TARDBP*, and *FOXD2*. Full results for all analyzed CNEEs, including FDR values, are provided in Supplementary Data 3, while genomic annotations and distances of the top-ranked CNEEs relative to nearby genes are provided in Supplementary Data 4.

**Figure 3.**
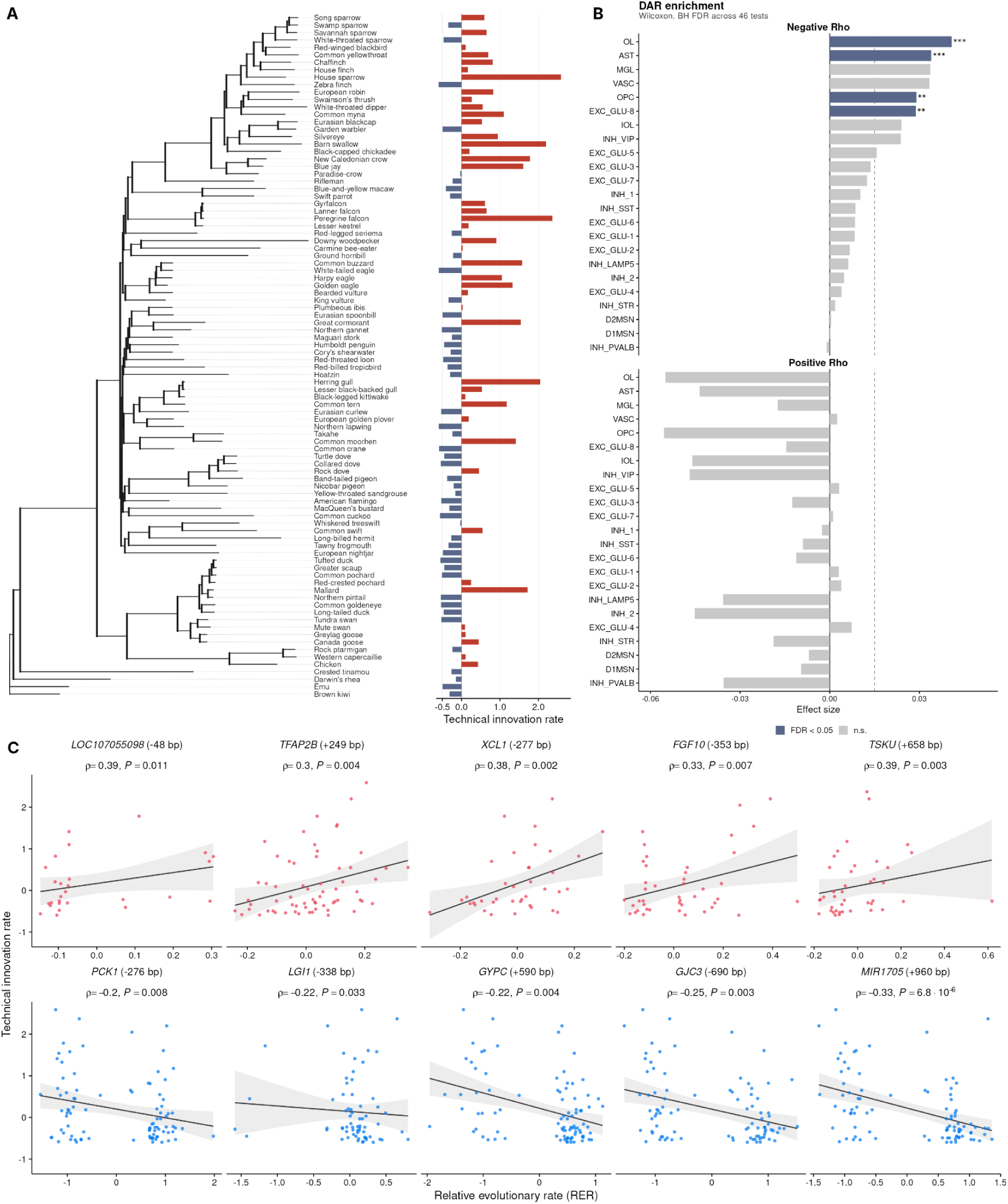
Phylogenetic distribution of technical innovation and associated promoter CNEEs. (A) Phylogeny of 92 bird species with per-species technical innovation rate. (B) Enrichment of CNEEs overlapping cell-type DARs in 23 brain cell types. Wilcoxon rank-sum tests compare −log10 permutation p-values of CNEEs overlapping a DAR with those of CNEEs that do not; effect size is the rank-biserial correlation. Tests were performed separately for CNEEs with negative (top) and positive (bottom) correlation. The p-values were adjusted by the Benjamini–Hochberg procedure across all 46 tests (23 cell types × 2 directions). Blue, FDR < 0.05; gray, not significant. Asterisks: * FDR < 0.05, ** FDR < 0.01, *** FDR < 0.001. The dashed line marks an arbitrary effect-size reference of 0.015. (C) Relative evolutionary rate (RER) versus technical innovation rate for ten promoter CNEEs lying within 1 kb of the transcription start site (TSS): the five closest positive associations (top row) and the five closest negative associations (bottom row), each ordered left to right by increasing absolute distance to TSS. Each point is one species. Red, positive ρ; blue, negative ρ (ρ and p shown above each panel are the CNEE-level RERconverge statistics: Pearson correlation across branches and parametric p). Lines show linear fits with 95% confidence intervals. None of these elements is significant after genome-wide multiple-testing correction.

Cell-type enrichment analysis revealed a significant overrepresentation of DARs among CNEEs showing negative associations between evolutionary rate and innovation scores (Figure 3B). Four of the 23 annotated cell types (oligodendrocytes, OL; astrocytes, AST; oligodendrocyte precursor cells, OPC; and immature excitatory glutamatergic neurons, EXC_GLU-8) remained significantly enriched after Benjamini–Hochberg correction across all 46 tests (23 cell types × 2 directions; FDR ≤ 0.01 for all four). The test compares the distribution of −log10 permutation p-values between all CNEEs that overlap a DAR and those that do not, and therefore does not depend on the threshold used to define nominally associated CNEEs; effect sizes were small (rank-biserial correlation 0.029–0.041). Detailed results of the DAR enrichment analysis are provided in Supplementary Data 4. In contrast, no comparable enrichment was detected among CNEEs showing positive associations between evolutionary rate and innovation scores (Figure 3B).

Among nominally associated CNEEs, 137 were classified as promoter-associated, defined as being located within 3 kb of TSS, including 79 with positive and 58 with negative correlations. We highlight ten of these elements, selected as the closest to the TSS among nominally associated CNEEs, which were located within 1 kb of the TSS (Figure 3C). These included CNEEs near a poorly characterized locus, *LOC107055098* (−48 bp; ρ = 0.39, *p =* 0.011); a key gluconeogenic enzyme, *PCK1* (−276 bp; ρ = −0.20, *p =* 0.008); a developmental transcription factor, *TFAP2B* (+249 bp; ρ = 0.30, *p =* 0.004); a chemokine involved in immune signaling, *XCL1* (−277 bp; ρ = 0.38, *p =* 0.002); a neuronal protein involved in synaptic function, *LGI1* (−338 bp; ρ = −0.22, *p =* 0.033); a membrane glycoprotein, *GYPC* (+590 bp; ρ = −0.22, *p =* 0.004); a fibroblast growth factor involved in development, *FGF10* (−353 bp; ρ = 0.33, *p =* 0.007); a secreted extracellular matrix-associated protein, *TSKU* (+658 bp; ρ = 0.39, *p =* 0.003); a gap-junction protein, *GJC3* (−690 bp; ρ = −0.25, *p =* 0.003); and a microRNA locus, *MIR1705* (+960 bp; ρ = −0.33, *p =* 6.8 × 10^-6^).

## Discussion

Technical innovation in birds is a complex phenotype that depends on many factors, including ecological conditions and phenotypic traits. Nevertheless, the behavioral solutions produced by an animal must ultimately have a physical basis in neural computation, which is implemented by neural networks whose development and function are shaped by gene activity. An intriguing feature of avian innovation is that species exhibiting high levels of innovation are often phylogenetically surrounded by species with substantially lower levels of the trait. Such a distribution raises the possibility that high innovation has evolved repeatedly across the avian phylogeny, or alternatively and less likely that it has been lost independently in multiple lineages. Either scenario provides an opportunity to use comparative approaches to investigate the evolutionary basis of innovative behavior and to ask which molecular features repeatedly accompany its emergence. Here, we addressed this question using comparative genomic approaches applied to high-quality avian genomes, predominantly generated as part of the VGP. By integrating innovation scores across the avian phylogeny with genome-wide analyses, we investigated molecular changes recurring across independent evolutionary trajectories of high innovation.

We first asked how variation in technical innovation is structured across the avian phylogeny. Phylogenetic signal quantifies the extent to which closely related species resemble one another in a given trait, but its estimation can be sensitive to sample size^45^. We therefore estimated Blomberg’s K and Pagel’s λ across three research-effort thresholds (50, 100, and 500), corresponding to 830, 509, and 76 species, respectively (Supplementary Data 1), and obtained consistent results across sampling schemes. Given the large sample size at the primary threshold, we focus on the magnitude of the estimated signal rather than the significance of the associated p-values. Technical innovation showed a weak phylogenetic signal according to K (K = 0.06, *p =* 0.015) and moderate phylogenetic dependence according to λ (λ = 0.59, *p =* 2.42 × 10⁻⁴³), in contrast to the stronger phylogenetic signals observed for relative brain size (K = 0.69; λ = 0.96) and generation length (K = 1.04; λ = 0.99). This contrast is consistent with broad-scale comparisons showing stronger phylogenetic structure for morphological and body-size traits than for behavioral traits across diverse taxa^46,50^. The weak phylogenetic structure of technical innovation suggests that closely related species can differ substantially in this trait, consistent with relatively high evolutionary lability. Such a pattern may arise through different evolutionary processes, including rapid divergence during adaptive radiation, divergent selection, or repeated convergence under similar ecological pressures^51^. However, phylogenetic signals alone cannot distinguish among these alternatives.

We then considered the evolution of coding and CNEEs separately to investigate whether different avian species may share a common molecular basis underlying innovative behavior. Our analysis of protein-coding sequences provides evidence that the evolutionary changes associated with high levels of technical innovation are not restricted to a single molecular pathway. We identified recurrent sequence changes across independent avian lineages with elevated innovation, including *CERCAM, VTG1, SLC7A1* and other genes spanning diverse functional categories. Some of these genes, including *AKAP5*, *ASIC1*, and *KDM5B*, have established roles in neuronal signaling, synaptic plasticity, or neural development. Others are involved in sensory biology, such as *PRSS56*, intracellular trafficking and protein homeostasis, such as *SEC16B* and *MGRN1*, metabolic and cellular processes, immune signaling, including *CD40* and *IL1B*, or extracellular matrix biology, including *ELN*. The recurrent evolution of *VTG1* is particularly notable given its previous implication in avian life-history evolution. *VTG1* encodes vitellogenin 1, a major egg-yolk protein involved in maternal provisioning, and Hughes^49^ identified its amino-acid composition as a recurrent molecular correlate of embryo incubation time across 34 avian species, suggesting that *VTG1* represents a genomic hotspot through which life-history variation can be reflected at the protein-coding level. The repeated occurrence of *VTG1* changes in independent high-innovation lineages therefore raises the possibility that the molecular basis of behavioral innovation may partly overlap with evolutionary changes in other components of avian life history. Specifically, this recurrent selection on a primary yolk-provisioning protein raises the possibility of a macroevolutionary trade-off: enhanced maternal investment and prolonged altricial development could provide the necessary metabolic and temporal foundation for the extended neural maturation required to support complex, innovative behaviors.

Thus, the recurrent evolution detected in protein-coding sequences does not point to a single canonical molecular pathway underlying innovation, but instead suggests that variation in this complex behavioral phenotype may involve multiple biological systems. These coding-sequence results are exploratory. Only high-innovation branches were tested and the functional categories are descriptive, so recurrence associated with innovation cannot yet be separated from genes that are positively selected in many birds regardless of innovation (immune genes such as CD40 and IL1B, ELN and PRSS56 are typical examples); closely related pairs, an unresolved Neoaves topology and the lack of recurrence at homologous sites add further caution, and the VTG1 signal has not been tested against life-history covariates such as incubation time. We will address these points with low-innovation sister branches, permuted foreground assignments, a background-controlled enrichment test and life-history covariates using the TOGA2 alignments.

Our analysis of CNEEs identified genomic regions whose evolutionary rates showed consistent associations with levels of innovation. For example, such regions were located in promoter regions of *NOTO* and within introns of the transcription factor *CELF2*. We therefore tested whether these regions overlapped genomic elements exhibiting differential chromatin accessibility across neuronal and glial cell types in the avian pallium, using data from Hecker *et al.*^12^, and detected significant enrichment in four cell types: astrocytes, oligodendrocytes, oligodendrocyte precursor cells, and immature excitatory glutamatergic neurons (EXC_GLU-8). This enrichment in an excitatory glutamatergic population aligns with prior evidence linking excitatory signaling to cognitive flexibility; for instance, divergent problem-solving abilities between closely related Barbados finches are associated with differential pallial expression of glutamate receptors^20^. The evolutionary constraint we observe in glutamatergic-associated regulatory elements may therefore reflect a deeply conserved genomic architecture upon which such lineage-specific modifications can act to facilitate technical innovation. Notably, these enrichments were restricted to regions showing a negative correlation between evolutionary rate and innovation. This pattern raises the possibility that regulatory regions associated with higher levels of innovation may be subject to evolutionary constraint, with their conservation reflecting functional importance for the development or maintenance of innovative behavior. One possible interpretation is that avian innovation relies, at least in part, on conserved regulatory programs that were established early in avian evolution and have subsequently been retained across divergent lineages. Under this scenario, independent evolutionary changes in innovation could arise through modifications of a deeply conserved regulatory architecture rather than through repeated evolution of entirely novel regulatory elements. We note that the effect sizes were small and that no individual CNEE was significant genome-wide; these results therefore indicate a modest, distributed shift in evolutionary rates rather than specific loci. Whether these conserved regulatory programs represent a shared developmental basis for innovation across birds remains an open question that will require functional and comparative studies across additional species and cell types.

Understanding the genetic basis of innovative behavior may provide new insights into the evolutionary processes that have shaped the emergence of advanced cognitive abilities in lineages distinct from our own. Despite the extensive behavioral database available for avian innovation and the growing number of high-quality avian genomes, the evolutionary origins of innovation have not previously been investigated at this scale across the avian phylogeny. By integrating variation in innovative behavior with comparative analyses of both protein-coding and CNEEs, our study provides a framework for investigating the molecular basis of complex cognitive phenotypes across independently evolving lineages. Future studies integrating comparative genomics with functional, neurobiological and behavioral approaches will be essential for determining how recurrent genomic changes translate into differences in cognition and behavior, and may ultimately inform efforts in bioengineering aimed at understanding and reproducing biological mechanisms underlying flexible problem solving.

## Data availability

The code used to generate and analyze the data is publicly available on GitHub at https://github.com/aadenisova/cognitive_evolution. Code for the identification of DARs and the RERConverge analysis was generated using Biomni, a general-purpose biomedical AI agent ^52^, and subsequently manually reviewed and verified. Supplementary Data are available from Zenodo (DOI: https://doi.org/10.5281/zenodo.24269192).

## Supplementary data

Supplementary Data 1. Phylogenetic_signal.xlsx. Blomberg’s K and Pagel’s λ for innovation, ecological, morphological and life-history traits at research-effort thresholds of 50, 100 and 500.

Supplementary Data 2. Positive_selection_aBSREL.xlsx. aBSREL results for the 39 genes with positive selection on at least one of the 13 high-innovation branches: numbers of branches tested and selected, species with and without selection, and a gene-by-branch matrix.

Supplementary Data 3. CNEE_RERconverge_results.csv. RERconverge results (ρ, permutational and parametric p-values, FDR) for all analyzed CNEEs.

Supplementary Data 4. CNEE_gene_and_cell_type_analyses.xlsx. Sheets: Nominally associated CNEEs (annotations and statistics of the 7,350 nominally associated CNEEs); Gene level statistics; DAR enrichment; Cell type key; Genomic context enrichment; Leave-one-out stability; Transform calibration.

## Notes

https://zenodo.org/records/24269192

### Competing Interest Statement

The authors have declared no competing interest.

## References

1. Kummer, H. & Goodall, J. Conditions of innovative behaviour in primates. Philos. Trans. R. Soc. Lond. B Biol. Sci. 308, 203–214 (1985).

2. Emery, N. J. & Clayton, N. S. The Mentality of Crows: Convergent Evolution of Intelligence in Corvids and Apes. Science 306, 1903–1907 (2004).

3. Güntürkün, O., Pusch, R. & Rose, J. Why birds are smart. Trends Cogn. Sci. 28, 197–209 (2024).

4. Regolin, L. et al. Numerical cognition in birds. Nat. Rev. Psychol. 4, 576–590 (2025).

5. Pepperberg, I. M. Cognitive and communicative abilities of Grey parrots. Appl. Anim. Behav. Sci. 100, 77–86 (2006).

6. Kenward, B., Weir, A. A. S., Rutz, C. & Kacelnik, A. Tool manufacture by naive juvenile crows. Nature 433, 121–121 (2005).

7. Taylor, A. H., Hunt, G. R., Medina, F. S. & Gray, R. D. Do New Caledonian crows solve physical problems through causal reasoning? Proc. R. Soc. B Biol. Sci. 276, 247–254 (2009).

8. Schnell, A. K., Amodio, P., Boeckle, M. & Clayton, N. S. How intelligent is a cephalopod? Lessons from comparative cognition. Biol. Rev. 96, 162–178 (2021).

9. Kverková, K., et al. The evolution of brain neuron numbers in amniotes. Proc. Natl. Acad. Sci. 119, e2121624119 (2022).

10. Zaremba, B. et al. Developmental origins and evolution of pallial cell types and structures in birds. Science 387, eadp5182 (2025).

11. Rueda-Alaña, E. et al. Evolutionary convergence of sensory circuits in the pallium of amniotes. Science 387, eadp3411 (2025).

12. Hecker, N. et al. Enhancer-driven cell type comparison reveals similarities between the mammalian and bird pallium. Science 387, eadp3957 (2025).

13. Lefebvre, L. A global database of feeding innovations in birds. Wilson J. Ornithol. 132, (2021).

14. Ducatez, S., Sol, D., Sayol, F. & Lefebvre, L. Behavioural plasticity is associated with reduced extinction risk in birds. *Nat*. Ecol. Evol. 4, 788–793 (2020).

15. Lefebvre, L., Reader, S. M. & Sol, D. Brains, Innovations and Evolution in Birds and Primates. Brain. Behav. Evol. 63, 233–246 (2004).

16. Mehlhorn, J., Hunt, G. R., Gray, R. D., Rehkämper, G. & Güntürkün, O. Tool-Making New Caledonian Crows Have Large Associative Brain Areas. Brain. Behav. Evol. 75, 63–70 (2010).

17. Hooper, R., Brett, B. & Thornton, A. Problems with using comparative analyses of avian brain size to test hypotheses of cognitive evolution. PLOS ONE 17, e0270771 (2022).

18. Audet, J.-N., Couture, M., Lefebvre, L. & Jarvis, E. D. Problem-solving skills are predicted by technical innovations in the wild and brain size in passerines. *Nat*. Ecol. Evol. 8, 806–816 (2024).

19. Audet, J.-N., Couture, M. & Jarvis, E. D. Songbird species that display more-complex vocal learning are better problem-solvers and have larger brains. Science 381, 1170–1175 (2023).

20. Audet, J.-N. et al. Divergence in problem-solving skills is associated with differential expression of glutamate receptors in wild finches. Sci. Adv. 4, eaao6369 (2018).

21. McKenzie, I. A. et al. Motor skill learning requires active central myelination. Science 346, 318–322 (2014).

22. Adamsky, A. et al. Astrocytic Activation Generates De Novo Neuronal Potentiation and Memory Enhancement. Cell 174, 59–71.e14 (2018).

23. Tibi, M. et al. A telencephalon cell type atlas for goldfish reveals diversity in the evolution of spatial structure and cell types. Sci. Adv. 9, eadh7693 (2023).

24. Sonnenberg, B. R., Branch, C. L., Pitera, A. M., Bridge, E. & Pravosudov, V. V. Natural Selection and Spatial Cognition in Wild Food-Caching Mountain Chickadees. Curr. Biol. CB 29, 670–676.e3 (2019).

25. Scharff, C. & White, S. A. Genetic components of vocal learning. Ann. N. Y. Acad. Sci. 1016, 325–347 (2004).

26. Cahill, J. A. et al. Positive selection in noncoding genomic regions of vocal learning birds is associated with genes implicated in vocal learning and speech functions in humans. Genome Res. 31, 2035–2049 (2021).

27. Wirthlin, M. E. et al. Vocal learning–associated convergent evolution in mammalian proteins and regulatory elements. Science 383, eabn3263 (2024).

28. Lee, C. et al. Insights into Convergent Evolution From Studying Amino Acid Patterns in Independent Lineages of Birds. Genome Biol. Evol. 17, evaf112 (2025).

29. Lipshutz, S. E. et al. Repeated behavioural evolution is associated with convergence of gene expression in cavity-nesting songbirds. *Nat*. Ecol. Evol. 9, 845–856 (2025).

30. Dussex, N. et al. A genome-wide investigation of adaptive signatures in protein-coding genes related to tool behaviour in New Caledonian and Hawaiian crows. Mol. Ecol. 30, 973–986 (2021).

31. Formenti, G. et al. The Vertebrate Genomes Project Phase I: A global reference genome resource. Preprint at 10.64898/2026.06.24.732306 (2026).

32. Kirilenko, B. M. et al. Integrating gene annotation with orthology inference at scale. Science 380, eabn3107 (2023).

33. Kowalczyk, A. et al. RERconverge: an R package for associating evolutionary rates with convergent traits. Bioinformatics 35, 4815–4817 (2019).

34. McTavish, E. J., et al. A complete and dynamic tree of birds. Proc. Natl. Acad. Sci. 122, e2409658122 (2025).

35. Gupta, A., Mirarab, S. & Turakhia, Y. Accurate, scalable, and fully automated inference of species trees from raw genome assemblies using ROADIES. Proc. Natl. Acad. Sci. 122, e2500553122 (2025).

36. 36. R: The R Project for Statistical Computing. https://www.r-project.org/.

37. Revell, L. J. phytools: an R package for phylogenetic comparative biology (and other things). Methods Ecol. Evol. 3, 217–223 (2012).

38. Stiller, J. et al. Complexity of avian evolution revealed by family-level genomes. Nature 629, 851–860 (2024).

39. Löytynoja, A. Phylogeny-aware alignment with PRANK. Methods Mol. Biol. 1079, 155–170 (2014).

40. Jordan, G. & Goldman, N. The Effects of Alignment Error and Alignment Filtering on the Sitewise Detection of Positive Selection. Mol. Biol. Evol. 29, 1125–1139 (2012).

41. Selberg, A., et al. Minus the Error: Testing for Positive Selection in the Presence of Residual Alignment Errors. Preprint at 10.7554/eLife.106921.1 (2025).

42. Smith, M. D. et al. Less Is More: An Adaptive Branch-Site Random Effects Model for Efficient Detection of Episodic Diversifying Selection. Mol. Biol. Evol. 32, 1342–1353 (2015).

43. Murrell, B. et al. Detecting individual sites subject to episodic diversifying selection. PLoS Genet. 8, e1002764 (2012).

44. Sackton, T. B. et al. Convergent regulatory evolution and loss of flight in paleognathous birds. Science 364, 74–78 (2019).

45. Kamilar, J. M. & Cooper, N. Phylogenetic signal in primate behaviour, ecology and life history. Philos. Trans. R. Soc. B Biol. Sci. 368, rstb.2012.0341, 20120341 (2013).

46. Blomberg, S. P., Garland, T. & Ives, A. R. TESTING FOR PHYLOGENETIC SIGNAL IN COMPARATIVE DATA: BEHAVIORAL TRAITS ARE MORE LABILE. Evolution 57, 717–745 (2003).

47. Pagel, M. Inferring evolutionary processes from phylogenies. Zool. Scr. 26, 331–348 (1997).

48. Pagel, M. Inferring the historical patterns of biological evolution. Nature 401, 877–884 (1999).

49. Hughes, A. L. Life-history evolution at the molecular level: adaptive amino acid composition of avian vitellogenins. Proc. R. Soc. B Biol. Sci. 282, 20151105 (2015).

50. Freckleton, R. P., Harvey, P. H. & Pagel, M. Phylogenetic Analysis and Comparative Data: A Test and Review of Evidence. Am. Nat. 160, 712–726 (2002).

51. Revell, L. J., Harmon, L. J. & Collar, D. C. Phylogenetic Signal, Evolutionary Process, and Rate. Syst. Biol. 57, 591–601 (2008).

52. Huang, K. et al. Autonomous biomedical research with an artificial intelligence agent. Science 393, eadz4351 (2026).

